# Large-library docking on personal computers with pyDOCK

**DOI:** 10.64898/2026.12.15.774363

**Authors:** Zack Mawaldi, Jongbin Kim, Yujin Wu, John J. Irwin, Brian K. Shoichet

**Author notes:** Contributed equally (Zack Mawaldi, Jongbin Kim, Yujin Wu).

## Abstract

Large library molecular docking has enabled the discovery of novel ligands, with both hit-rates and ligand potencies improving as libraries grow from the millions to the billions and beyond. However, docking at this scale is currently limited to high-performance computing clusters and their accompanying infrastructure. Here we introduce pyDOCK, a fast Python re-write and wrapper of the UCSF DOCK 3.8 pipeline, enabling molecular docking and scripting at the tens-of-millions compound scale on personal computers. pyDOCK encompasses all the steps of the DOCK3.8 screening pipeline, reproduces reference DOCK3.8 scores and poses on the DUDE-Z benchmark, and is faster than the original DOCK3.8 binary. To test pyDOCK, we redocked three published campaigns at the 10-, 50-, and 100-million compound scales. Running in the background during normal daily use, the docking screens completed in 28 hours across one Macbook, 3 days on two, and 7 days on three, respectively, recovering almost all previously discovered agonists, with potencies ranging from nanomolar to micromolar. pyDOCK thus seems effective as a platform for large-library docking on commodity hardware, lowering barriers-to-entry to ligand discovery while enabling scripting and rapid development of new docking methods.

## Introduction

Structure-based virtual screening has matured into a reliable approach for identifying novel ligands against diverse target classes^1–3^. Concurrently, make-on-demand chemical libraries, such as the REAL database from Enamine^4–6^ and others annotated in ZINC22^7–9^, have grown rapidly, enabling prospective discovery of potent ligands against G protein-coupled receptors, enzymes, and other therapeutic targets^10–12^. As the libraries have grown from millions to hundreds of millions, to billions, both hit rates and the affinity of the docking hits have improved^13–15^, revealing new chemotypes not seen in smaller libraries^16^.

Despite these advances, most large-library docking methods^17–24^ depend on large computational resources^25^ with scaling to tens of millions or billions of compounds relying on extensive parallelization on High-Performance Computing (HPC) clusters^26^ or cloud computing^27^. For DOCK3.8 in particular, scaling is constrained by infrastructure requirements, namely terabyte-scale local ligand conformer library storage, batch-job orchestrators, and Linux-compatible Fortran executables^28,29^. Consequently, ultra-large docking remains largely inaccessible to groups without dedicated HPC infrastructure.

Here, we investigate lowering the barrier to modern large-library docking, with the goal of making 100-million-scale compound libraries tractable on small groups of commodity computers. To this end, we describe pyDOCK, a rewritten Python implementation of DOCK3.8 that extends Python accessibility to this large library screening approach while improving runtime performance and preserving full backward compatibility with the reference program. With pyDOCK, inputs, parameters, and numerical outputs remain interoperable with existing workflows, allowing prior validation studies^28–30^ to transfer directly to the updated stack. Key features of the new package include: 1) single-step installation of all docking dependencies, 2) on-the-fly cloud streaming of pre-computed ligand conformers to bypass local storage limits, 3) a Pythonic rewrite that runs approximately twice as fast as the original binary, while enabling scripting for pipeline and method development, 4) numerical parity with the original DOCK3.8 binary, demonstrated via benchmarking against the DUDE-Z dataset^31^ and re-docking of previous large-library campaigns^32–34^. Together, pyDOCK provides a tool for drug discovery scientists and non-specialists looking for a light method to begin to explore large chemical libraries, without the need for large infrastructures and complicated installation and set-up, and also for method developers that now do not depend on having access to a high-performance compute cluster to use DOCK3.8.

## Results

### pyDOCK unifies the docking pipeline into one installable package

We have written pyDOCK as a standalone, scriptable package that encompasses the entire docking pipeline. Historically, preparing for a large screen campaign with DOCK3.8 requires several independent programs with their own dependencies^29^. For DOCK3.8, these include Blastermaster for protein grid generation, DockOpt for grid optimization, a set of software and scripts for ligand building (or more recently, MolSanitizer^35^), and Fortran DOCK3.8 binary for ligand docking. Each software contains its own language, package, and compiler dependencies, with no interoperability. pyDOCK unifies the docking pipeline via a Python interface that orchestrates the entire DOCK3.8 workflow, all installable with a single command via PIP (package installer for Python) (**Fig. 1a**). The package directly wraps underlying legacy software (e.g. DMS^36^, SphGen^37^, QNIFFT^38^) that were facilitated by legacy pipeline scripts. Furthermore, we pre-compiled these legacy programs into a published python installable package, enabling pyDOCK to support all common operating systems and processor architectures. This enables pyDOCK to be a simple “plug-and-play” one-command install onto any system.

**Figure 1.**
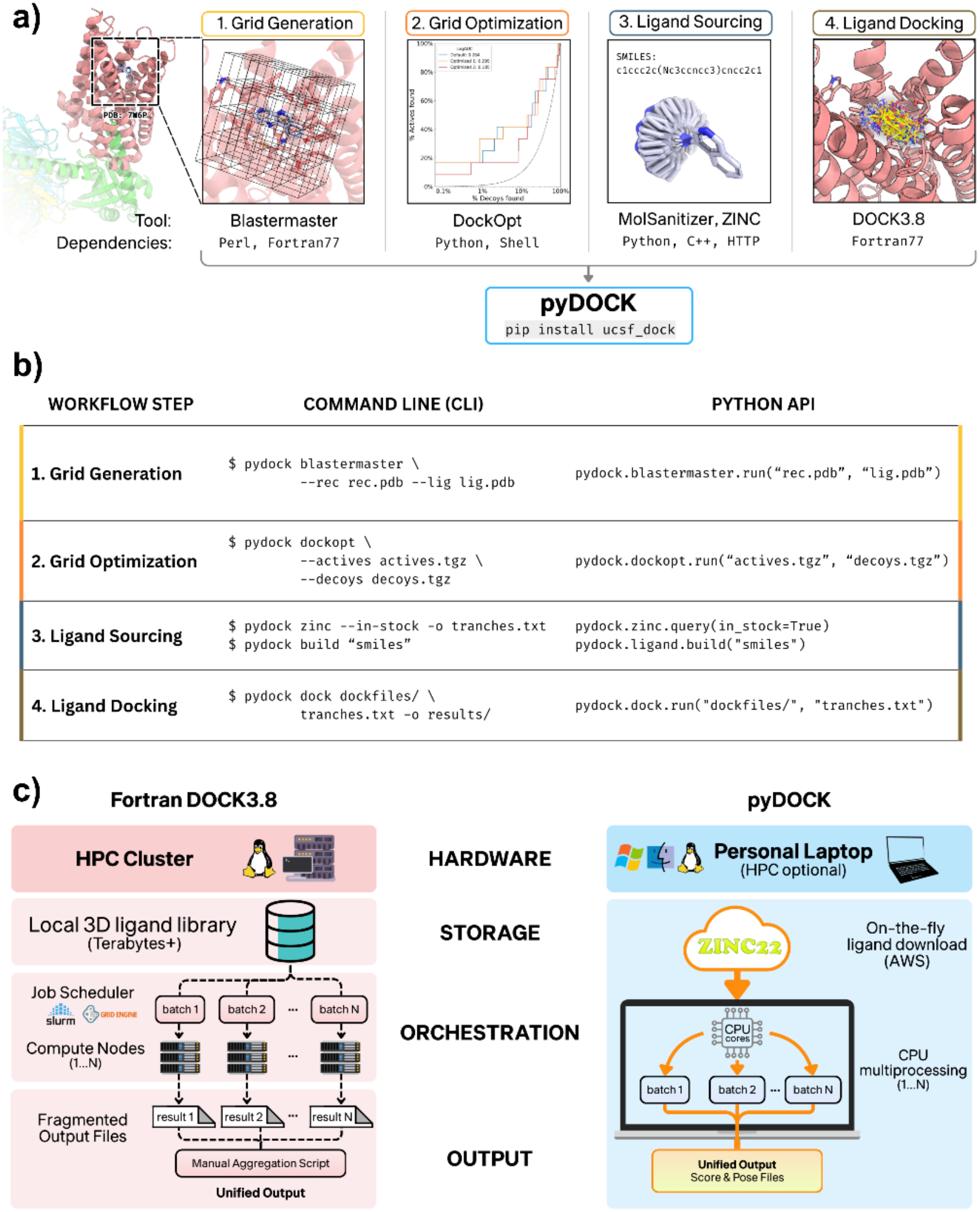
pyDOCK unifies DOCK3.8 screening pipeline on personal computers. (**a**) Calculating then optimizing energy potential grids for scoring, sourcing ligands (building via MolSanitizer or download from ZINC database), and ligand docking. pyDOCK wraps around legacy binaries and orchestrates steps between them. (**b**) Side-by-side comparison of pyDOCK CLI commands and Python API calls across all pipeline stages. (**c**) Large-scale-screen architecture comparison between legacy Fortran DOCK3.8 and pyDOCK. pyDOCK enables end-to-end virtual screening on laptops across operating systems by replacing terabyte-scale local ZINC mirrors and job schedulers (Slurm/Sun Grid Engine) with on-the-fly AWS cloud streaming and native CPU multiprocessing.

Architecturally, we designed pyDOCK to be modular and relatively easy to use. The package provides access to all required functions and steps to dock via both a Command Line Interface (CLI) and an API (**Fig. 1b**). This addresses three unmet needs: first, it lowers the barrier to entry for the non-specialist by providing access to each step with one simple command. Second, it provides direct access to package functions that allow DOCK3.8 to be scriptable. Third, it enables method development through an extensible and modular code base design. Ultimately, the new architecture of the package lowers the barrier to entry into using DOCK3.8, while providing more granular control for the trained specialist.

### pyDOCK implements from-the-cloud ZINC query and download

pyDOCK enables large-scale screening of ZINC22 on local computers via on-the-fly download of pre-calculated ligand conformers (**Fig. 1c**). Across users, computing and storing billions of ligand conformers locally is redundant and requires terabytes of disk space unavailable on commodity hardware. Meanwhile, the ZINC22 database already hosts these pre-built ligand conformers for free on AWS^7^; however, downloading the full repository locally remains prohibitive. To bridge this gap, pyDOCK implements a streaming utility that queries and fetches requested ZINC22 tranches (sorted by cLogP, heavy atom count, and charge) directly from the cloud. Given a simple text list of target tranches, pyDOCK downloads, docks, and immediately deletes each tranche in a rolling fashion, with optional multi-core parallelization across both download and docking threads. Together, on-the-fly streaming and native local parallelization eliminate massive storage requirements and maximize local compute efficiency, enabling large-scale docking on personal computers.

### Python re-implementation of DOCK3.8 docking algorithm

Rather than wrapping the legacy Fortran77 DOCK3.8 binary, we have implemented the core DOCK3.8 docking algorithm in native Python. A new implementation addresses two long-standing needs: first, it decouples DOCK3.8 from obsolete Fortran77, enabling more scientists to use, develop methods for, and script with DOCK3.8. Second, a line-by-line code review and profiling modernized and simplified the codebase removing many algorithmic inefficiencies. We reimplemented the codebase using Claude Code running an instance of Opus 4.6. The implementation was structured in stages — scoring^39^, sampling^30^, minimization^40^ — with human review at each stage. Additionally, to overcome Python’s slow runtime overhead, we accelerated core functions with Numba^41^, which compiles numerical Python functions “Just-In-Time” into optimized machine code. Finally, runtime bottlenecks were iteratively found and optimized using code speed profiler cProfile^41^. Overall, the reimplementation simplified the codebase, while making the core docking runtime algorithm twice as fast (**Fig. S1** -see Methods for further technical detail).

### pyDOCK achieves near-exact docking agreement with Fortran DOCK3.8

We tested pyDOCK’s ability to reproduce Fortran DOCK3.8 results by docking and comparing the benchmark DUDE-Z set using both implementations. Pooling all docked DUDE-Z ligands shows almost all ligand scores deviated by <10^−3^ kcal/mol from their reference DOCK3.8 scores, essentially exact correspondence (**Fig. 2c**). In turn, active vs decoy early and total enrichment on all of the 42 DUDE-Z targets are either exact or close to it measured by logAUC of ROC curves (**Fig. 2a, b; Table S2**). Poses were almost all recapitulated within 0.1 Å by RMSD (**Fig. 2d**). The remaining 0.05% of poses outside the 0.1Å range had near identical scores to the DOCK3.8 binary scores and were within noise range of the score’s reimplementation (**Fig. S2**).

**Figure 2.**
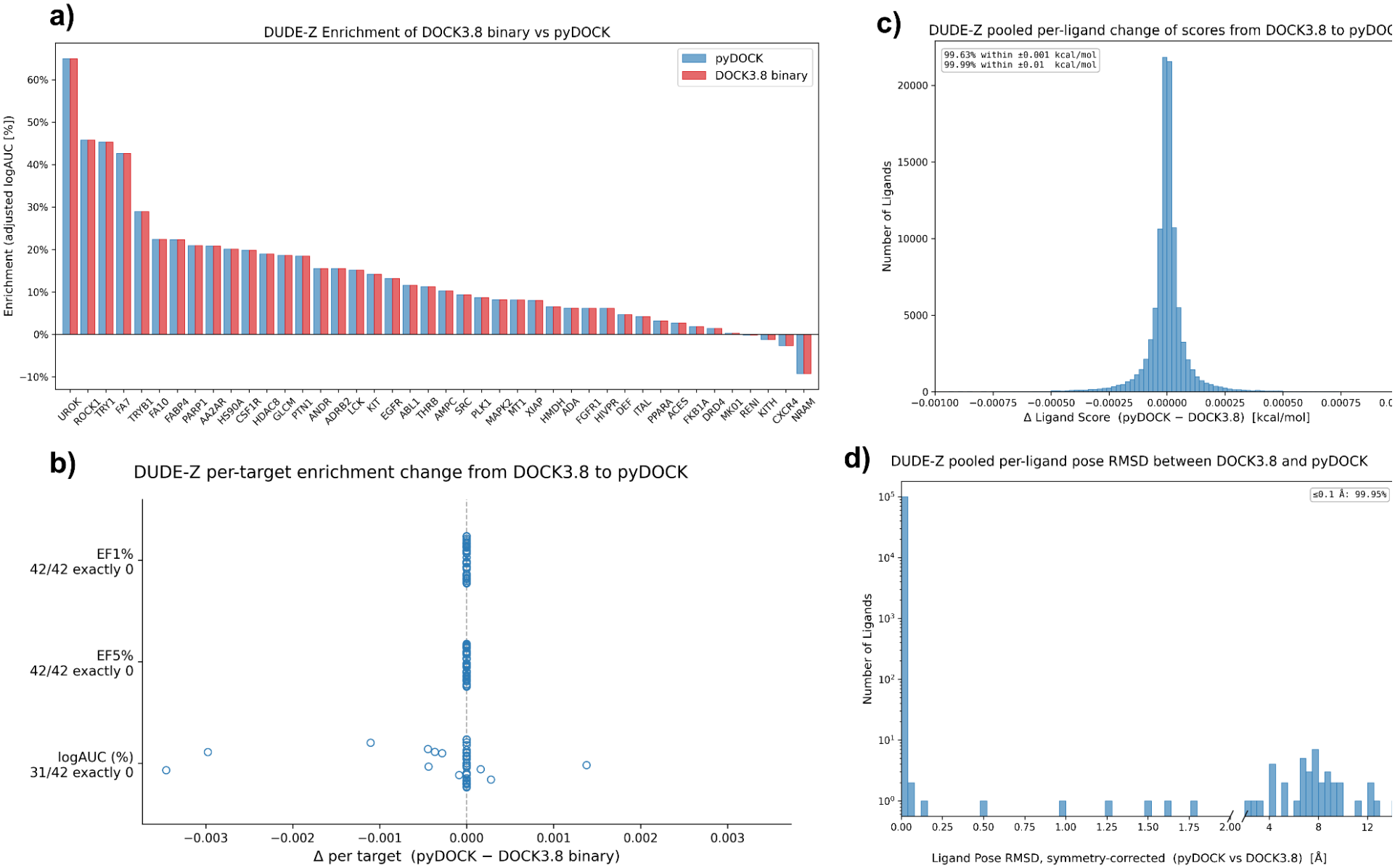
Comparison of pyDOCK’s implementation of the core docking algorithm with the original Fortran DOCK3.8 implementation binary. (**a**) Adjusted logAUC (%) performance of both pyDOCK and DOCK3.8 Binary on the DUDE-Z benchmark set. (**b**) Differences in adjusted logAUC (%), Enrichment Factor (EF) 1% and EF5% between pyDOCK and DOCK3.8 Binary. All targets for EF1% and EF5% had exact values, while 31 out of 42 had exact logAUC (%) values (**c**) Δscores between pyDOCK and DOCK3.8 binary of all docked DUDE-Z ligand scores. 99.63% of docked ligands are within ±0.001kcal/mol and 99.99% are within ±0.01kcal/mol (**d**) Symmetry-corrected in-place RMSD between pyDOCK and DOCK3.8 binary of all docked DUDE-Z ligand poses. 99.95% of poses are under 0.1Å.

### Analyzing docking speed between a MacBook Pro M3 and a computing cluster

We next characterized the computational performance of pyDOCK on both commonly found server and consumer CPUs. To isolate the performance improvement stemming from pyDOCK, we first benchmarked the original Fortran-based DOCK3.8 and pyDOCK against the DUDE-Z actives and decoy set on the same AMD EPYC 2GHz CPU. Twelve of the 42 DUDE-Z targets used more extensive conformational sampling, with 5000 orientations sampled per ligand rather than the 1000 orientations used for the remaining targets. Across these more intensively sampled sets, pyDOCK reduced docking time by 2.0- to 3.5-fold relative to DOCK3.8 (**Fig. 3a**), with a smaller acceleration observed for targets using 1000 orientations per conformer.

**Figure 3.**
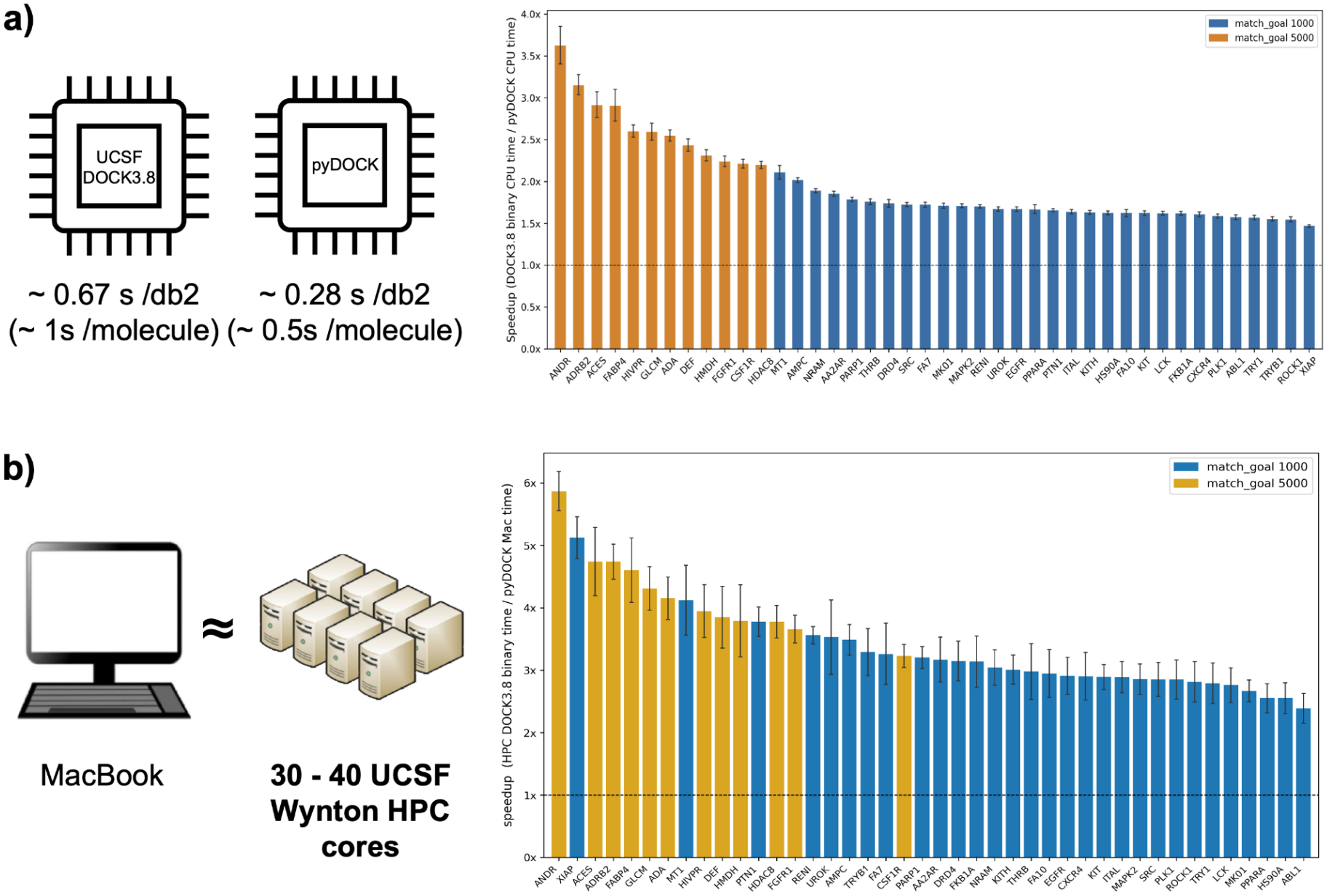
Computational speedup on the DUDE-Z docking benchmark. Comparison of the original DOCK3.8 binary and pyDOCK executed (**a**) on the same CPU (AMD EPYC 7662, 2GHz) and (**b**) on different computing architectures: DOCK3.8 on UCSF Wynton CPU cores and pyDOCK on an Apple Silicon MacBook.

By docking across the DUDE-Z benchmark with pyDOCK on MacBook (with an 11-core Apple Silicon M3 Pro) and with DOCK3.8 with UCSF Wynton HPC cluster, we get a practical comparison for docking throughput rather than a direct hardware-matched benchmark. For each target, docking was parallelized across five CPU cores on the MacBook and ten CPU cores on Wynton, and runtimes were subsequently normalized by the number of CPU cores used. Assigning multiple cores to run docking jobs on each target removes bias from scheduling nodes across MacBook and Wynton HPC. Across all 42 DUDE-Z targets, both implementations produced near identical, unminimized docking poses and scores (**Fig. 2**). pyDOCK on the M3 Pro required between 0.052 and 0.91 seconds per compound per core, compared with 0.12 to 1.73 seconds per compound per core for DOCK3.8 on Wynton (**Supplementary Data 1**). The computation varied among targets. For example, the ANDR benchmark was docked nearly six-fold faster per core with pyDOCK on the M3 Pro than with DOCK3.8 on Wynton. Across the benchmark, the MacBook achieved approximately three- to four-fold greater per-core docking throughput (**Fig. 3b**). Thus, based on the DUDE-Z benchmark, an 11-core M3 Pro MacBook provided an aggregate docking throughput comparable to approximately 40 Wynton CPU cores. These results suggest that pyDOCK can make large-library docking practical on readily available consumer hardware while retaining the docking results of the original method.

### Docking up to 94 million compounds on laptops

We evaluated pyDOCK by redocking three past DOCK3.8 large-library screens at increasing scales, targeting *α*2A adrenergic receptor^32^, TAAR1^33^ and the dopamine D4 receptor^34^, using the exact docking grids and subsets of the ZINC database from the original campaigns. Docking 14.6 million fragment-like compounds against the *α*2A receptor’s orthosteric site on a single MacBook took about a day (**Fig. 4a**), while the TAAR1 screen of 51.4 million fragment-like aminergic ligands took 3 days split across two MacBooks (**Fig. 4b**). Scaling up to the 93.8 million cation dopamine D4 screen used three MacBooks, each running for approximately 7 days, including downloads of ligand conformers from ZINC15 (**Fig. 4c**).

**Figure 4.**
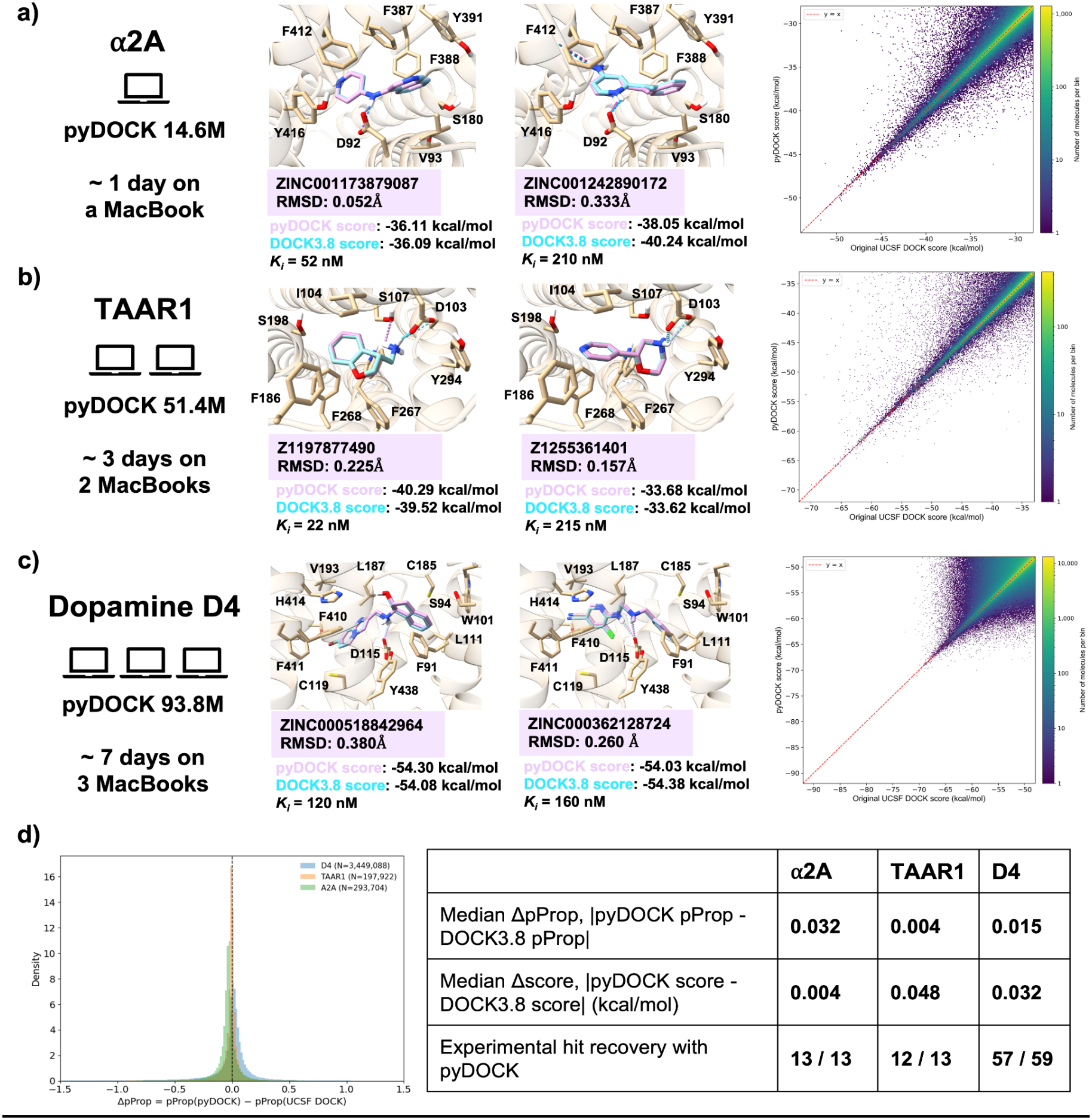
Large-scale retrospective docking of three campaigns. DOCK3.8 and pyDOCK poses overlaid for potent hits and score-to-score correlation plots for top-scoring compounds are shown. (**a**) 14.6 million docking in *α*2A adrenergic receptor took 1 day on a single MacBook, with ZINC001173879087 (*K_i_* = 52 nM) and ZINC001242890172 (*K_i_* = 210 nM) poses shown. Scores correlate with Pearson correlation = 0.958, Δscore of 0.004 kcal/mol, (**b**) 51.4 million docking in TAAR1 took 3 days on two MacBooks, with Z1197877490 (*K_i_* = 22 nM) and Z1255361401 (*K_i_* = 215 nM) poses shown. Scores correlate with Pearson correlation = 0.950, Δscore of 0.048 kcal/mol. (**c**) 93.8 million docking in dopamine D4 receptor took 7 days on three MacBooks, with ZINC000518842964 (*K_i_* = 120 nM) and ZINC000362128724 (*K_i_* = 160 nM) poses shown. Scores correlate with Pearson correlation = 0.843, Δscore of 0.015 kcal/mol. (**d**) Normalized distribution of ΔpProp between pyDOCK and DOCK3.8 screen under their score thresholds for all three campaigns (*α*2A: -28 kcal/mol, TAAR1: -33 kcal/mol, D4: -48 kcal/mol), and a summary of median ΔpProp, median Δscore, and hit recovery with pyDOCK.

pyDOCK recovered key hits from all three campaigns. In the *α*2A screen, of the 16 compounds with binding p*K_i_* > 5, 13 ranked among the top 500,000, including the novel agonists ‘9087 (*K_i_* = 52 nM) and ‘0172 (*K_i_* = 210 nM)^32^. Two ligands fell outside the cutoff, and a third sterically clashed with the protein. These failures also occurred when redocking them with the original DOCK3.8 binary, suggesting the differences arose from a change in the ligand conformers stored between ZINC15 and those in ZINC22 (**Fig. 4a - c, Supplementary Data 2**). For TAAR1, 14 novel actives emerged from the original docking screen^33^. Twelve of fourteen, including Z1197877490 (*K_i_* = 22 nM) and Z1255361401 (*K_i_* = 215 nM), were recovered under the score threshold of -33 kcal/mol, the criterion used in the original paper^33^. One of the two remaining ligands fell outside the cutoff with both implementations. The other, Z2590548459, was the only experimental hit that recovered below the screening threshold by DOCK3.8 but not by pyDOCK, with its pyDOCK score of -32.37 kcal/mol barely missing the threshold (**Table S3**). The larger dopamine D4 campaign included 549 experimentally tested compounds, of which 81 were active with 10 µM to sub-nM potencies in concentration response^34^. At a -48 kcal/mol score cutoff (matching the top ∼1% score threshold of the other screens), 59 of 81 docked compounds rescored within the threshold in DOCK3.8, suggesting the remainder missed due to the current ZINC library storing different conformers than those used in the original screen (**Table S3**). 57 of 59, including ‘2964 (*K_i_* = 120 nM) and ‘8724 (*K_i_* = 160 nM), were recovered with pyDOCK below -48 kcal/mol (**Fig. 4d**, **Supplementary Data 4**). Across all three campaigns, poses of known hits with nanomolar *K_i_* values agreed between DOCK3.8 and pyDOCK to within sub-Ångström RMSD (**Fig 4a - c**).

Unlike in the DUDE-Z benchmark, all three large-library docking screens included stochastic pose minimization. To ensure, in aggregate, the new pyDOCK package returns near-identical results to the original DOCK binary, we grouped best-scoring compounds from each campaign to compare scores and ranks for docking hits. In *α*2A screen, top 293,704 compounds scoring below -28 kcal/mol with both DOCK3.8 and pyDOCK were sampled and correlated well with Pearson correlation of 0.958 (**Fig. 4a**), with a median Δscore (pyDOCK score - DOCK3.8 score) of 0.004 kcal/mol. Perfect correlation and recovery was not possible because the minimizer is not deterministic^40^, and this was validated with unminimized scores showing nearly perfect correlation with minimal residuals (**Fig. S3**). Similarly, top 197,922 compounds scored below -33 kcal/mol from TAAR1 screen with both DOCK3.8 and pyDOCK, where their scores correlated strongly (Pearson r = 0.950, Δscore = 0.048 kcal/mol). Similar results with D4 screen followed, as scoring top 3,449,088 compounds scored below -48 kcal/mol, yielded Pearson r = 0.843, Δscore = 0.032 kcal/mol. Finally, we investigated preservation of individual compound rank across the method. We calculated the difference of pProp, the negative logarithm of fractional rank (pProp = -log (fractional rank), so a molecule that ranks among the top 0.01% of the docked ligands would have a pProp of 4)^13,14^ in the pyDOCK campaign and in the original DOCK3.8 binary campaign. Median ΔpProp for top scoring molecules from the *α*2A screen was 0.032, from the TAAR1 screen was 0.004, and from the D4 screen was 0.015, indicating there was near-zero shift in rank in all screens (**Fig. 4d**).

## Discussion

Despite the impact of large library docking, its broad adoption has been limited by its reliance on high-performance computing and fragmented toolchains. Three key insights emerged while redesigning DOCK3.8 for personal computers. First, consolidating legacy pipeline tools into a single, scriptable Python package lowers the barrier to both routine screening and method development and scripting. Second, minimizing local hardware overhead — by streaming pre-generated ligand conformers on the fly, rewriting inefficient code, and parallelizing across local CPU cores — extracts maximum performance from commodity hardware, in our case allowing a single laptop to approach the throughput of a 40-core HPC cluster. Third, this accessibility comes without compromise to accuracy: across the non-stochastic DUDE-Z docking, pyDOCK reproduces reference DOCK3.8 poses and scores with near-exact fidelity, and re-docking against past large library docking campaign targets reliably recovers both high-ranking molecules and novel, experimentally tested actives. Docking hundred-million scale libraries now seems practical on personal computers by a wide community.

Several caveats merit consideration. First, pyDOCK is by no means the first docking suite to offer an accessible Python interface; widely used packages such as AutoDock Vina, Schrödinger Glide, and CCDC GOLD^19,22,23^ provide Python APIs, indeed, these have served as inspiration for our own work. We do note that by combining dock runtime improvements with pre-calculated ZINC ligand streaming, pyDOCK is, to our knowledge, the only package capable of screening tens of millions of compounds on a personal computer on the scale of days. Second, while chemical space prioritization methods, such as, ChemSTEP, HNSW, V-SYNTHES, and Thompson Sampling^4,42–44^ will play an increasingly critical role in navigating trillion-scale libraries, integrating them with pyDOCK requires further adaptation. Because pyDOCK derives much of its speed from streaming pre-generated ZINC conformers packaged in multi-molecule tranches, cherry-picking individual compounds currently requires either generating 3D conformers manually or restructuring ZINC to support fast single-molecule indexing. Finally, ease of software use does not equate to ease of obtaining satisfactory results. During setup preparation, it is easy to over-optimize on retrospective benchmarks and inadvertently overfit to known actives. Thus, even with a “plug-and-play” pipeline, careful model tuning and validation remain essential for prospective experimental success^29^.

These limitations should not obscure the main observations of this study: screening hundred million scale molecular libraries is now feasible on commodity hardware, ready to run in the background of everyday laptop use, accessible to almost any scientist. By pairing on-the-fly cloud conformer streaming with algorithmic optimizations and a unified, scriptable Python interface, pyDOCK removes compute and storage barriers to large-scale structure-based ligand discovery. While we have restricted ourselves to running on up to three personal computers, docking is embarrassingly parallelizable, and perhaps approaching billion scale libraries may be achieved by even loose coordination among multiple personal computers. pyDOCK will benefit from community tinkering and optimization, and we provide it freely under the BSD-3-Clause license via pip and at https://github.com/docking-org/pyDOCK.

## Methods

### DOCK3.8 re-implementation in Python

The docking algorithm was reimplemented in Python using an instance of Opus 4.6 in Claude Code, following recommended best practices in Claude Code Documentation (<u>code.claude.com/docs</u>). We divided the implementation into three main stages: scoring^39^, sampling^30^, and minimization^40^ with provided numerical pass-fail test cases for the Opus 4.6 instance to recapitulate given DOCK3.8’s deterministic nature^30^. For scoring, the goal was to recapitulate ligand scores from provided input ligand coordinates, ligand atom van der Waals (vdw), electrostatic and desolvation values, and the protein grids. For sampling, we provided pre-built ligand conformers and their docked scores and poses to recapitulate. For minimization, given its stochasticity, we provided distributions of minimized ligand scores to recapitulate given the starting unminimized poses. The model was provided access to the original Fortran77 codebase and UCSF DOCK wiki (wiki.docking.org). We also instructed the model to write core scoring, sampling, and minimization functions in Numba, with fastmath compiler option enabled. At the end of each stage, generated code was manually reviewed and modified for quality assurance (style and simplicity) and correctness against the original source code. This strategy allowed us to implement DOCK3.8 in stages while keeping human input in the loop.

After the initial working implementation, we optimized the code for speed by iterative rounds of profiling (using cProfile^41^) and Claude Code edits. We used Claude Code’s goal feature to test ideas and check retention of DOCK3.8 behavior via docked ligand test cases. We found three major inefficiencies in the original implementation through this approach (**Table S1**, **Fig. S1**). First, the original clique finding algorithm used in the ligand-protein sphere matching brute-force enumerated and tested every potential clique. The reimplementation avoids redundant clique testing by depth-first search (DFS) traversal of cliques with backtracking^45^. Second, in the same algorithm, an array was unnecessarily large and repeatedly cleared rather than re-used at every tested node used to generate cliques. Third, during hierarchical pose scoring^46^, the original implementation fully scored intermediate ligand sub-conformations (“confs”) even if other sub-conformations in the final pose (“sets”) are sterically clashing with the protein (“bumped”). pyDOCK defers full scoring until all pose constituent sub-conformations pass “bump” filtering, eliminating wasted full scoring of unused sub-conformations in final poses. In total, these changes sped up pyDOCK’s docking runtime from 1.84x slower than the original Fortran binary to 3.84x faster than the initial implementation (**Fig. S1**).

### Comparing Virtual Screening Performance with DUDE-Z

To dock actives and decoys across 42 targets in DUDE-Z benchmark set with DOCK3.8 suite, we used pre-generated docking grids from https://dudez.docking.org/, including the van der Waals term based on the AMBER force fields using CHEMGRID, Poisson-Boltzmann-based electrostatic potentials using QNIFFT^38^, and the context-dependent ligand desolvation using SOLVMAP^47^. We explicitly used property-matched DUDE-Z decoys for enrichment analysis and unminimized poses for sampling. The docking grids for PUR2 target in the DUDE-Z benchmark were made to minimize docking poses, so it was excluded for pooled score and pose sampling since it would no longer be deterministic. To calculate the inherent improvement in docking throughput, we assigned a single AMD EPYC 7662 640-Core Processor (2GHz) per DUDE-Z target to dock with the existing DOCK binary and with pyDOCK. Then, to avoid a node-specific artifact for scheduling jobs, docking jobs for each DUDE-Z target were submitted across 10 CPU cores in UCSF Wynton for original DOCK3.8 package, and across 5 CPU cores in Apple Silicon, all of which were normalized per db2 docked per CPU core, giving an estimated number of MacBook-equivalent Wynton CPU cores for docking.

The docking performance was compared using multiple metrics: Area Under the semi-logarithmic Receiver Operating Characteristic Curves (logAUC), the enrichment factor at 1% and 5% (EF1%, EF5%). Additionally, we also pooled per-ligand change of scores and pose Root-Mean Squared Difference (RMSD) between DOCK3.8 and pyDOCK.

### Retrospective large-scale docking

To reproduce the large-scale docking results from previous campaigns, we redocked specific subsets of the ZINC database. The *α*2A receptor and TAAR1 predominantly recognize small aminergic ligands, and their libraries comprised compounds with 10-16 and 5-20 heavy atoms, respectively, from ZINC22 (https://cartblanche.docking.org) with cLogP < 3.5. For the *α*2A screen, we docked 14,637,005 unique compounds using pyDOCK, of which 5,438,798 were successfully scored without matching failures, clashes or bumps. The original docking grid we used was derived from the dexmedetomidine-bound structure (PDB: 7EJA), modified to include only 40 matching spheres defined from the xylazine-docked pose^32^. The original campaign used molecules from the ZINC15 library, while we used the latest ZINC22 database for this work. For the TAAR1 screen, we used the same docking grid as in the previous campaign, prepared from the active-state of cryo-EM structure (PDB: 8W8A)^33^. We docked 51,418,331 compounds using pyDOCK, of which 2,451,456 were successfully scored. For dopamine D4, we reproduced the previous screen by docking ZINC15 cations with molecular weights ≤ 350 Da and cLogP < 3.5, using the docking grids obtained from lsd.docking.org^34^. We docked 93,815,586 compounds using pyDOCK, of which 67,800,342 were successfully scored without matching failures, clashes or bumps.

To ensure the previous top-scoring, potent experimental binders are not excluded due to database discrepancy, we have separately built all docking hits using the building pipeline: protonation states and tautomers at physiological pH (7.4) were enumerated using JChem (ChemAxon). Initial 3D conformations were generated from SMILES using CORINA, followed by semi-empirical calculation of partial atomic charges and desolvation energies using AMSOL 7.1. Conformational ensembles were generated using OMEGA (OpenEye), with the MMFF94S force field, and resulting ensembles were organized into hierarchical databases, taking 600 conformers per compound within a 12 kcal/mol energy window. All the docking poses were minimized using the standard DOCK3.8 stochastic minimizer. Some previously validated hits could not be recovered within the respective score thresholds because the specific ligand conformers that yielded top-scoring poses in the original campaigns were no longer available in the current ZINC libraries and could not be reproduced by regenerating conformers from the corresponding SMILES strings. These hits fell outside the respective score cutoffs in both pyDOCK and DOCK3.8 (**Table S3**). To verify that an imperfect score-to-score agreement comes from minimizer, we also redocked the same libraries without minimization in both pyDOCK and DOCK3.8 for the *α*2A screen, with a more lenient score cutoff of -20 kcal/mol.

## ASSOCIATED CONTENT

### Data and Code Availability

pyDOCK is released under an open-source license at https://github.com/docking-org/pyDOCK. In this package, we also include a portable MacOS-compatible original Fortran implementation wrapped with Python, to provide a reference implementation. Documentation, installation instructions, and a tutorial reproducing the previous large-scale virtual screening workflow are provided with the release. The ZINC22 library is freely available at https://cartblanche22.docking.org, and large-scale docking data are available at lsd.docking.org. Detailed illustration of docking time on different computer architecture, and pyDOCK score outputs for large-scale docking screens are provided as separate dataset highlighted in the Supporting Information File.

## Supporting Information

Supporting Information is available free of charge at ____ and includes: **Table S1.** Algorithm changes from Fortran77 DOCK3.8 to pyDOCK **Table S2.** LogAUC and enrichment factors for 42 DUDE-Z targets **Table S3.** Docking scores and affinities of α2A, TAAR1, and D4 hits

**Figure S1.** Effect of algorithm changes on pyDOCK speed

**Figure S2.** Score differences for divergent DUDE-Z poses

**Figure S3.** Unminimized α2A docking scores for pyDOCK and DOCK3.8

**Dataset 1.** DUDE-Z docking runtime on consumer hardware

**Dataset 2.** α2A docking ranks and scores for top-scoring molecules

**Dataset 3.** TAAR1 docking ranks and scores for top-scoring molecules **Dataset 4.** D4 docking ranks and scores for top-scoring molecules

## Author Contributions

Z.M., Y.W., and J.K. equally contributed to this work.

Y.W. for the idea, initial prototyping, implementation, and on-the-fly ZINC streaming

Z.M. for the idea and implementation of Numba python rewrite of pyDOCK, and orchestrating the remainder of the pipeline into one package.

J.K. method testing, data curation, analysis

Z.M., Y.W., J.K., B.K.S, original draft writing

Z.M., Y.W., J.K., B.K.S, J.J.I, writing review and editing

B.K.S, J.J.I, funding acquisition, supervision

## Notes

The authors declare the following competing financial interests: B.K.S. is co-founder of Epiodyne, BlueDolphin, and Deep Apple Therapeutics, and serves on SAB for Schrödinger LLC, and Vilya Therapeutics, on the SRB of Genentech, and consults for Frontier Discovery. J.J.I. is a co-founder of BlueDolphin LLC and of Deep Apple Therapeutics. The remaining authors declare no competing interest.

## Acknowledgments

Supported by US National Institutes of Health grants R35GM122481 (to BKS) and R01GM71896 (to JJI). We thank Andrii Kyrylchuk, and several members of the lab for helpful conversations and feedback during the method’s development. We would also like to thank UCSF Wynton Compute Cluster for providing and maintaining the HPC environment used to test the package.

