## Supplementary Information for "Large-library docking on personal computers with pyDOCK"

† Contributed equally
* Corresponding author: [bshoichet@gmail.com](mailto:bshoichet@gmail.com);

**Table of Contents**

**Tables**

**Table S1.** Algorithm changes from Fortran77 DOCK3.8 to pyDOCK	S3

**Table S2.** LogAUC and enrichment factors for 42 DUDE-Z targets	S4

**Table S3.** Docking scores and affinities of α2A, TAAR1, and D4 hits	S7

**Figures**

**Figure S1.** Effect of algorithm changes on pyDOCK speed	S14

**Figure S2.** Score differences for divergent DUDE-Z poses	S15

**Figure S3.** Unminimized α2A docking scores for pyDOCK and DOCK3.8	S16

**Supplementary datasets**

**Dataset 1.** DUDE-Z docking runtime on consumer hardware

**Dataset 2.** α2A docking ranks and scores for top-scoring molecules

**Dataset 3.** TAAR1 docking ranks and scores for top-scoring molecules

**Dataset 4.** D4 docking ranks and scores for top-scoring molecules

| **Function** | **Old implementation** | **New implementation** | **Location in DOCK3.8** | **Location in pyDOCK** |
| --- | --- | --- | --- | --- |
| Find ligand-protein sphere matches via clique search | Enumerate and test every possible clique combination for each starting seed node | DFS testing of clique combination for each starting seed node, with backtracking | fullmatch subroutine in fullmatch.f | _run_matching_kernel function in pydock/dock/pyDOCK/sampling/_kernels.py |
| Size of neighbors array for every candidate clique from an initial seed node | Set to (maxpts*maxpts/2) + 1, where maxpts=100 | Size array to max possible size of L_number_spheres * R_number_spheres + 2 | sphmatches in combinematches.f line 22 | candidate_pairs in pydock/dock/pyDOCK/sampling/_kernels.py line 712 |
| Scoring candidate ligand-protein configurations | Score confs first then assemble into sets, even if some confs are never made into valid sets | Score only vdw component of confs first, then score remaining components when needed in sets | calc_score_sets in score_sets.f | functions _stage_a_conf and _stage_b_conf used in _dock_orient_loop in pyDOCK/sampling/_kernels.py |

**Table S1.** Table of algorithm changes between original Fortran77 DOCK3.8 implementation and pyDOCK. Each change has the listed code’s function, old implementation method, new implementation method, and location of change in both original Fortran77 code and python code.

| **Target** | **logAUC_pyDOCK** | **logAUC_binary** | **dlogAUC** | **EF1%_pyDOCK** | **EF1%_binary** | **dEF1%** | **EF5%_pyDOCK** | **EF5%_binary** | **dEF5%** |
| --- | --- | --- | --- | --- | --- | --- | --- | --- | --- |
| **AA2AR** | 20.7945 | 20.7945 | 0.0000 | 13.2262 | 13.2262 | 0.0000 | 6.5553 | 6.5553 | 0.0000 |
| **ABL1** | 11.5832 | 11.5832 | 0.0000 | 2.2525 | 2.2525 | 0.0000 | 2.7825 | 2.7825 | 0.0000 |
| **ACES** | 2.6963 | 2.6967 | -0.0004 | 4.1667 | 4.1667 | 0.0000 | 2.5000 | 2.5000 | 0.0000 |
| **ADA** | 6.2585 | 6.2571 | 0.0014 | 3.2332 | 3.2332 | 0.0000 | 0.9826 | 0.9826 | 0.0000 |
| **ADRB2** | 15.5408 | 15.5408 | 0.0000 | 10.5926 | 10.5926 | 0.0000 | 5.8731 | 5.8731 | 0.0000 |
| **AMPC** | 10.2724 | 10.2724 | 0.0000 | 6.4490 | 6.4490 | 0.0000 | 6.0657 | 6.0657 | 0.0000 |
| **ANDR** | 15.5888 | 15.5888 | 0.0000 | 7.8613 | 7.8613 | 0.0000 | 3.9838 | 3.9838 | 0.0000 |
| **CSF1R** | 19.8638 | 19.8641 | -0.0003 | 11.3172 | 11.3172 | 0.0000 | 5.6586 | 5.6586 | 0.0000 |
| **CXCR4** | -2.5905 | -2.5905 | 0.0000 | 0.0000 | 0.0000 | 0.0000 | 0.0000 | 0.0000 | 0.0000 |
| **DEF** | 4.6579 | 4.6577 | 0.0002 | 5.7783 | 5.7783 | 0.0000 | 1.5650 | 1.5650 | 0.0000 |
| **DRD4** | 1.4655 | 1.4655 | 0.0000 | 0.0000 | 0.0000 | 0.0000 | 1.9725 | 1.9725 | 0.0000 |
| **EGFR** | 13.1747 | 13.1747 | 0.0000 | 9.4167 | 9.4167 | 0.0000 | 4.8153 | 4.8153 | 0.0000 |
| **FA10** | 22.4061 | 22.4096 | -0.0035 | 9.4947 | 9.4947 | 0.0000 | 7.2243 | 7.2243 | 0.0000 |
| **FA7** | 42.6699 | 42.6699 | 0.0000 | 40.6190 | 40.6190 | 0.0000 | 12.0440 | 12.0440 | 0.0000 |
| **FABP4** | 22.3477 | 22.3477 | 0.0000 | 22.3022 | 22.3022 | 0.0000 | 5.3569 | 5.3569 | 0.0000 |
| **FGFR1** | 6.1492 | 6.1492 | 0.0000 | 6.9246 | 6.9246 | 0.0000 | 3.5410 | 3.5410 | 0.0000 |
| **FKB1A** | 1.8241 | 1.8241 | 0.0000 | 0.0000 | 0.0000 | 0.0000 | 0.4615 | 0.4615 | 0.0000 |
| **GLCM** | 18.6160 | 18.6160 | 0.0000 | 0.0000 | 0.0000 | 0.0000 | 7.9398 | 7.9398 | 0.0000 |
| **HDAC8** | 18.9096 | 18.9097 | -0.0001 | 11.9220 | 11.9220 | 0.0000 | 5.1124 | 5.1124 | 0.0000 |
| **HIVPR** | 6.1417 | 6.1417 | 0.0000 | 0.0000 | 0.0000 | 0.0000 | 3.1812 | 3.1812 | 0.0000 |
| **HMDH** | 6.5648 | 6.5652 | -0.0004 | 3.2722 | 3.2722 | 0.0000 | 2.6472 | 2.6472 | 0.0000 |
| **HS90A** | 20.0819 | 20.0819 | 0.0000 | 8.7811 | 8.7811 | 0.0000 | 6.3345 | 6.3345 | 0.0000 |
| **ITAL** | 4.2454 | 4.2454 | 0.0000 | 11.1437 | 11.1437 | 0.0000 | 2.3014 | 2.3014 | 0.0000 |
| **KIT** | 14.1974 | 14.1974 | 0.0000 | 6.8899 | 6.8899 | 0.0000 | 3.8013 | 3.8013 | 0.0000 |
| **KITH** | -1.2095 | -1.2095 | 0.0000 | 3.7375 | 3.7375 | 0.0000 | 0.7541 | 0.7541 | 0.0000 |
| **LCK** | 15.1199 | 15.1210 | -0.0011 | 12.0090 | 12.0090 | 0.0000 | 3.8442 | 3.8442 | 0.0000 |
| **MAPK2** | 8.1482 | 8.1482 | 0.0000 | 4.1143 | 4.1143 | 0.0000 | 1.1228 | 1.1228 | 0.0000 |
| **MK01** | 0.2799 | 0.2799 | 0.0000 | 0.0000 | 0.0000 | 0.0000 | 1.0411 | 1.0411 | 0.0000 |
| **MT1** | 8.1340 | 8.1340 | 0.0000 | 2.8608 | 2.8608 | 0.0000 | 2.3513 | 2.3513 | 0.0000 |
| **NRAM** | -9.1777 | -9.1777 | 0.0000 | 0.0000 | 0.0000 | 0.0000 | 0.0000 | 0.0000 | 0.0000 |
| **PARP1** | 20.9062 | 20.9059 | 0.0003 | 9.6137 | 9.6137 | 0.0000 | 5.5950 | 5.5950 | 0.0000 |
| **PLK1** | 8.6989 | 8.6989 | 0.0000 | 2.5501 | 2.5501 | 0.0000 | 2.1001 | 2.1001 | 0.0000 |
| **PPARA** | 3.2137 | 3.2137 | 0.0000 | 5.4643 | 5.4643 | 0.0000 | 2.7321 | 2.7321 | 0.0000 |
| **PTN1** | 18.4162 | 18.4192 | -0.0030 | 16.9611 | 16.9611 | 0.0000 | 5.7753 | 5.7753 | 0.0000 |
| **RENI** | -0.0809 | -0.0805 | -0.0004 | 3.1188 | 3.1188 | 0.0000 | 1.9323 | 1.9323 | 0.0000 |
| **ROCK1** | 45.7267 | 45.7267 | 0.0000 | 34.6951 | 34.6951 | 0.0000 | 11.6188 | 11.6188 | 0.0000 |
| **SRC** | 9.3200 | 9.3200 | 0.0000 | 6.7530 | 6.7530 | 0.0000 | 3.2408 | 3.2408 | 0.0000 |
| **THRB** | 11.2519 | 11.2519 | 0.0000 | 10.2586 | 10.2586 | 0.0000 | 2.7356 | 2.7356 | 0.0000 |
| **TRY1** | 45.3158 | 45.3158 | 0.0000 | 32.4188 | 32.4188 | 0.0000 | 11.4712 | 11.4712 | 0.0000 |
| **TRYB1** | 28.9230 | 28.9230 | 0.0000 | 16.9091 | 16.9091 | 0.0000 | 6.2769 | 6.2769 | 0.0000 |
| **UROK** | 64.9348 | 64.9348 | 0.0000 | 54.5593 | 54.5593 | 0.0000 | 16.3846 | 16.3846 | 0.0000 |
| **XIAP** | 8.0883 | 8.0883 | 0.0000 | 8.4534 | 8.4534 | 0.0000 | 3.4554 | 3.4554 | 0.0000 |

**Table S2.** Table of pyDOCK and original DOCK3.8 Fortran compiled binary evaluated on the 42 DUDE-Z targets. Log-adjusted area under curve (LogAUC) is evaluated for both methods, and their change (logAUC_pyDOCK - logAUC_binary). Enrichment factor (EF) of both 1% and 5% of ligands, and their difference is evaluated across the two methods.

| **target** | **name** | **pydock score (kcal/mol)** | **dock38 score (kcal/mol)** | **delta score (kcal/mol)** | **pKi** | **pydock_failure_mode** | **dock38_failure_mode** |
| --- | --- | --- | --- | --- | --- | --- | --- |
| D4 | ZINC000155719879 | -69.0844 | -69.27 | -0.1856 | 6.34 |  |  |
| D4 | ZINC000375299581 | -67.824 | -67.46 | 0.3640 | 6.74 |  |  |
| D4 | ZINC000191583186 | -67.7613 | -67.62 | 0.1413 | 5.86 |  |  |
| D4 | ZINC000609076791 | -65.6938 | -66.00 | -0.3062 | 6.48 |  |  |
| D4 | ZINC000464682470 | -65.1719 | -65.13 | 0.0419 | 5.46 |  |  |
| D4 | ZINC000247398558 | -64.8168 | -64.74 | 0.0768 | 6.68 |  |  |
| D4 | ZINC000539926398 | -64.3816 | -63.57 | 0.8116 | 5.49 |  |  |
| D4 | ZINC000651262870 | -64.15 | -64.12 | 0.0300 | 6.36 |  |  |
| D4 | ZINC000419278537 | -63.9144 | -65.05 | -1.1356 | 5.95 |  |  |
| D4 | ZINC000270269326 | -63.6676 | -63.71 | -0.0424 | 6.30 |  |  |
| D4 | ZINC000601953994 | -63.548 | -63.28 | 0.2680 | 6.01 |  |  |
| D4 | ZINC000176752603 | -63.3904 | -63.39 | 0.0004 | 6.52 |  |  |
| D4 | ZINC000646092836 | -62.5227 | -62.53 | -0.0073 | 5.44 |  |  |
| D4 | ZINC000373387982 | -62.4251 | -62.64 | -0.2149 | 5.60 |  |  |
| D4 | ZINC000368226385 | -62.3614 | -63.73 | -1.3686 | 5.93 |  |  |
| D4 | ZINC000467716766 | -61.3913 | -61.37 | 0.0213 | 6.15 |  |  |
| D4 | ZINC000572302473 | -60.6704 | -60.84 | -0.1696 | 6.04 |  |  |
| D4 | ZINC000265738616 | -60.3836 | -60.27 | 0.1136 | 5.65 |  |  |
| D4 | ZINC000429271342 | -60.0922 | -60.17 | -0.0778 | 5.77 |  |  |
| D4 | ZINC000480496068 | -59.8816 | -60.03 | -0.1484 | 5.53 |  |  |
| D4 | ZINC000657852679 | -59.465 | -61.22 | -1.7550 | 5.46 |  |  |
| D4 | ZINC000293543779 | -59.2024 | -59.43 | -0.2276 | 5.92 |  |  |
| D4 | ZINC000085334606 | -58.4744 | -58.44 | 0.0344 | 5.17 |  |  |
| D4 | ZINC000560268239 | -57.2923 | -57.26 | 0.0323 | 5.84 |  |  |
| D4 | ZINC000277343296 | -57.0699 | -56.77 | 0.2999 | 5.39 |  |  |
| D4 | ZINC000437075156 | -56.9308 | -56.95 | -0.0192 | 6.72 |  |  |
| D4 | ZINC000493204343 | -56.7128 | -56.74 | -0.0272 | 5.61 |  |  |
| D4 | ZINC000464771011 | -56.6402 | -56.64 | 0.0002 | 6.85 |  |  |
| D4 | ZINC000415558697 | -55.7579 | -56.44 | -0.6821 | 6.00 |  |  |
| D4 | ZINC000127859549 | -55.7484 | -56.36 | -0.6116 | 6.59 |  |  |
| D4 | ZINC000613759362 | -55.5822 | -55.56 | 0.0222 | 5.41 |  |  |
| D4 | ZINC000130532671 | -55.4826 | -55.80 | -0.3174 | 6.49 |  |  |
| D4 | ZINC000449156693 | -55.1686 | -55.10 | 0.0686 | 6.12 |  |  |
| D4 | ZINC000466408491 | -54.8852 | -56.99 | -2.1048 | 5.41 |  |  |
| D4 | ZINC000657498570 | -54.6297 | -56.59 | -1.9603 | 5.61 |  |  |
| D4 | ZINC000525237972 | -54.4736 | -54.46 | 0.0136 | 5.23 |  |  |
| D4 | ZINC000569686370 | -54.3816 | -54.54 | -0.1584 | 6.26 |  |  |
| D4 | ZINC000518842964 | -54.295 | -54.08 | 0.2150 | 6.92 |  |  |
| D4 | ZINC000649689957 | -54.091 | -54.68 | -0.5890 | 5.48 |  |  |
| D4 | ZINC000362128724 | -54.0318 | -54.38 | -0.3482 | 6.80 |  |  |
| D4 | ZINC000348555593 | -53.7992 | -53.94 | -0.1408 | 5.57 |  |  |
| D4 | ZINC000294513981 | -53.4071 | -53.64 | -0.2329 | 5.50 |  |  |
| D4 | ZINC000425369559 | -53.0215 | -51.98 | 1.0415 | 5.66 |  |  |
| D4 | ZINC000561217259 | -52.9862 | -53.00 | -0.0138 | 5.09 |  |  |
| D4 | ZINC000609540377 | -52.4485 | -52.46 | -0.0115 | 5.41 |  |  |
| D4 | ZINC000584683200 | -52.3732 | -52.37 | 0.0032 | 5.51 |  |  |
| D4 | ZINC000425345543 | -52.2446 | -52.47 | -0.2254 | 5.60 |  |  |
| D4 | ZINC000640028109 | -51.8946 | -51.86 | 0.0346 | 6.09 |  |  |
| D4 | ZINC000418958962 | -51.6201 | -49.64 | 1.9801 | 5.26 |  |  |
| D4 | ZINC000651686924 | -51.3978 | -51.13 | 0.2678 | 5.59 |  |  |
| D4 | ZINC000237938360 | -51.1687 | -52.48 | -1.3113 | 6.74 |  |  |
| D4 | ZINC000602586979 | -51.1397 | -50.93 | 0.2097 | 5.59 |  |  |
| D4 | ZINC000584136937 | -49.6426 | -50.13 | -0.4874 | 5.11 |  |  |
| D4 | ZINC000358506216 | -49.3784 | -56.28 | -6.9016 | 6.60 |  |  |
| D4 | ZINC000566614319 | -49.2356 | -49.35 | -0.1144 | 5.95 |  |  |
| D4 | ZINC000433256163 | -49.2215 | -48.65 | 0.5715 | 5.61 |  |  |
| D4 | ZINC000449548054 | -48.8553 | -49.31 | -0.4547 | 5.19 |  |  |
| D4 | ZINC000647173016 | -47.9672 | -48.05 | -0.0828 | 5.08 |  |  |
| D4 | ZINC000268141382 | -46.8559 | -47.93 | -1.0741 | 6.25 |  |  |
| D4 | ZINC000431415543 | -46.5974 | -46.28 | 0.3174 | 5.20 |  |  |
| D4 | ZINC000068812227 | -46.1286 | -45.99 | 0.1386 | 5.34 |  |  |
| D4 | ZINC000535008050 | -45.4234 | -47.93 | -2.5066 | 5.48 |  |  |
| D4 | ZINC000497056051 | -45.3256 | -50.14 | -4.8144 | 5.65 |  |  |
| D4 | ZINC000279624908 | -43.6485 | -43.42 | 0.2285 | 5.38 |  |  |
| D4 | ZINC000414571266 | -43.2866 | -41.94 | 1.3466 | 5.21 |  |  |
| D4 | ZINC000278933042 | -43.0726 | -43.25 | -0.1774 | 6.57 |  |  |
| D4 | ZINC000474810522 | -42.5934 | -42.61 | -0.0166 | 5.55 |  |  |
| D4 | ZINC000631235817 | -42.5469 | -43.08 | -0.5331 | 5.45 |  |  |
| D4 | ZINC000615622500 | -40.6385 | -42.29 | -1.6515 | 6.82 |  |  |
| D4 | ZINC000567992445 | -39.9919 | -39.90 | 0.0919 | 6.07 |  |  |
| D4 | ZINC000127166269 | -39.4826 | -39.39 | 0.0926 | 5.21 |  |  |
| D4 | ZINC000621433143 | -38.2208 | -38.14 | 0.0808 | 7.74 |  |  |
| D4 | ZINC000484629121 | -35.6027 | -36.55 | -0.9473 | 5.58 |  |  |
| D4 | ZINC000594232893 | -31.3332 | -32.61 | -1.2768 | 5.26 |  |  |
| D4 | ZINC000264073851 | -28.4031 | -28.43 | -0.0269 | 5.81 |  |  |
| D4 | ZINC000465129598 | -25.8478 | -25.87 | -0.0222 | 7.10 |  |  |
| D4 | ZINC000517755157 | -20.6116 | -20.72 | -0.1084 | 5.28 |  |  |
| D4 | ZINC000413570733 |  |  |  | 6.89 | intra-ligand clash | no viable poses |
| D4 | ZINC000480408888 |  |  |  | 6.40 | intra-ligand clash | no viable poses |
| D4 | ZINC000092642352 |  |  |  | 6.09 | intra-ligand clash | no viable poses |
| D4 | ZINC000573216829 |  |  |  | 5.84 | intra-ligand clash | no viable poses |
| Alpha2A | ZINC001173879087 | -36.11 | -36.09 | 0.0236 | 7.14 |  |  |
| Alpha2A | ZINC001240664622 | -33.8392 | -39.04 | 5.2041 | 6.96 |  |  |
| Alpha2A | ZINC001242282998 | -33.3785 | -32.82 | 0.5576 | 6.60 |  |  |
| Alpha2A | ZINC000301627464 | -30.3928 | -29.75 | 0.6424 | 6.47 |  |  |
| Alpha2A | ZINC000648153983 | -37.3681 | -37.92 | 0.5539 | 6.19 |  |  |
| Alpha2A | ZINC000043561493 | -16.196 | -16.38 | 0.1886 | 5.92 |  |  |
| Alpha2A | ZINC001242890172 | -38.0532 | -40.24 | 2.1906 | 5.92 |  |  |
| Alpha2A | ZINC001240663928 | -34.6987 | -36.26 | 1.5611 | 5.82 |  |  |
| Alpha2A | ZINC000721196064 | -28.3682 | -28.20 | 0.1727 | 5.46 |  |  |
| Alpha2A | ZINC000386111627 | -41.8349 | -42.03 | 0.1906 | 5.37 |  |  |
| Alpha2A | ZINC001243110327 | -36.8879 | -36.74 | 0.1460 | 5.37 |  |  |
| Alpha2A | ZINC000225502004 | -33.7611 | -33.34 | 0.4218 | 5.25 |  |  |
| Alpha2A | ZINC001174514167 |  |  |  | 5.19 | bump | bump |
| Alpha2A | ZINC001240651438 | -37.5618 | -37.42 | 0.1412 | 5.14 |  |  |
| Alpha2A | ZINC001244368689 | -27.2435 | -26.70 | 0.5451 | 5.05 |  |  |
| Alpha2A | ZINC000051955264 | -37.6277 | -36.78 | 0.8460 | 5.03 |  |  |
| TAAR1 | ZINCcj0000002gSF | -51.9617 | -53.20 | 1.2383 | 5.53 |  |  |
| TAAR1 | ZINCbd0000002Cxp | -41.7078 | -39.24 | 2.4678 | 5.41 |  |  |
| TAAR1 | ZINCel000000ZhUM | -40.4851 | -41.18 | 0.6949 | 5.03 |  |  |
| TAAR1 | ZINCbh0000002DSB | -40.2934 | -39.52 | 0.7734 | 7.66 |  |  |
| TAAR1 | ZINCbg0000002DEe | -38.9037 | -38.91 | 0.0063 | 7.47 |  |  |
| TAAR1 | ZINCey000000C7Tw | -37.0284 | -37.05 | 0.0216 | 6.09 |  |  |
| TAAR1 | ZINCcm0000002EAW | -35.6665 | -35.44 | 0.2265 | 5.60 |  |  |
| TAAR1 | ZINCcd0000002gVM | -33.685 | -33.62 | 0.0650 | 6.51 |  |  |
| TAAR1 | ZINCdf000001oqrA | -33.2382 | -33.93 | 0.6918 | 4.76 |  |  |
| TAAR1 | ZINCcn0000002ry9 | -30.2813 | -31.45 | 1.1687 | 6.93 |  |  |
| TAAR1 | ZINCer0000002Srj | -34.7133 | -34.10 | 0.6133 | 4.80 |  |  |
| TAAR1 | ZINChm000000Gu6n | -32.3655 | -37.58 | 5.2145 | 5.01 |  |  |
| TAAR1 | ZINCgm000000M8UF | -48.7188 | -48.44 | 0.2788 | 4.85 |  |  |
| TAAR1 | ZINCcr0000000JH8 | -42.763 | -40.38 | 2.3830 | 5.35 |  |  |

**Table S3.** Experimental hits across 𝛼2A, TAAR1, and D4 campaigns docked scores with the original DOCK3.8 binary and pyDOCK. Change in score across the two methods, experimental pKi, and docking failure mode (if applicable) are tabulated.

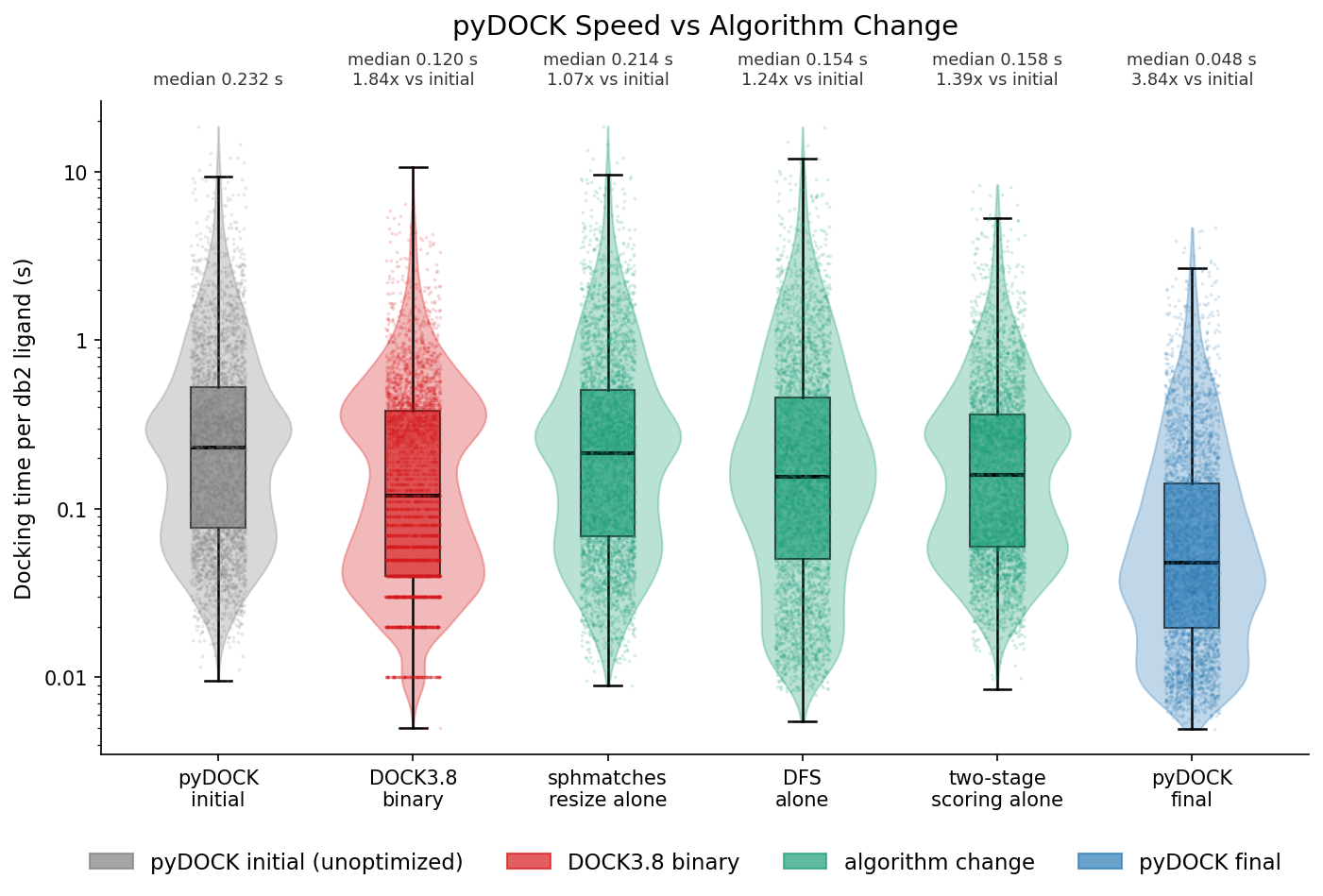

**Figure S1.** pyDOCK speed as a function of algorithm change. Tested conditions are the initial pyDOCK implementation, Fortran DOCK3.8 binary, sphmatches resize fix, DFS clique finding algorithm, two-stage scoring, and the final version of pyDOCK. Each condition was tested on a single AMD EPYC 7662 2GHz core, best of 3 attempts, on 4,200 randomly selected ligands, 100 db2 ligands from each of the 42 tested DUDE-Z targets.

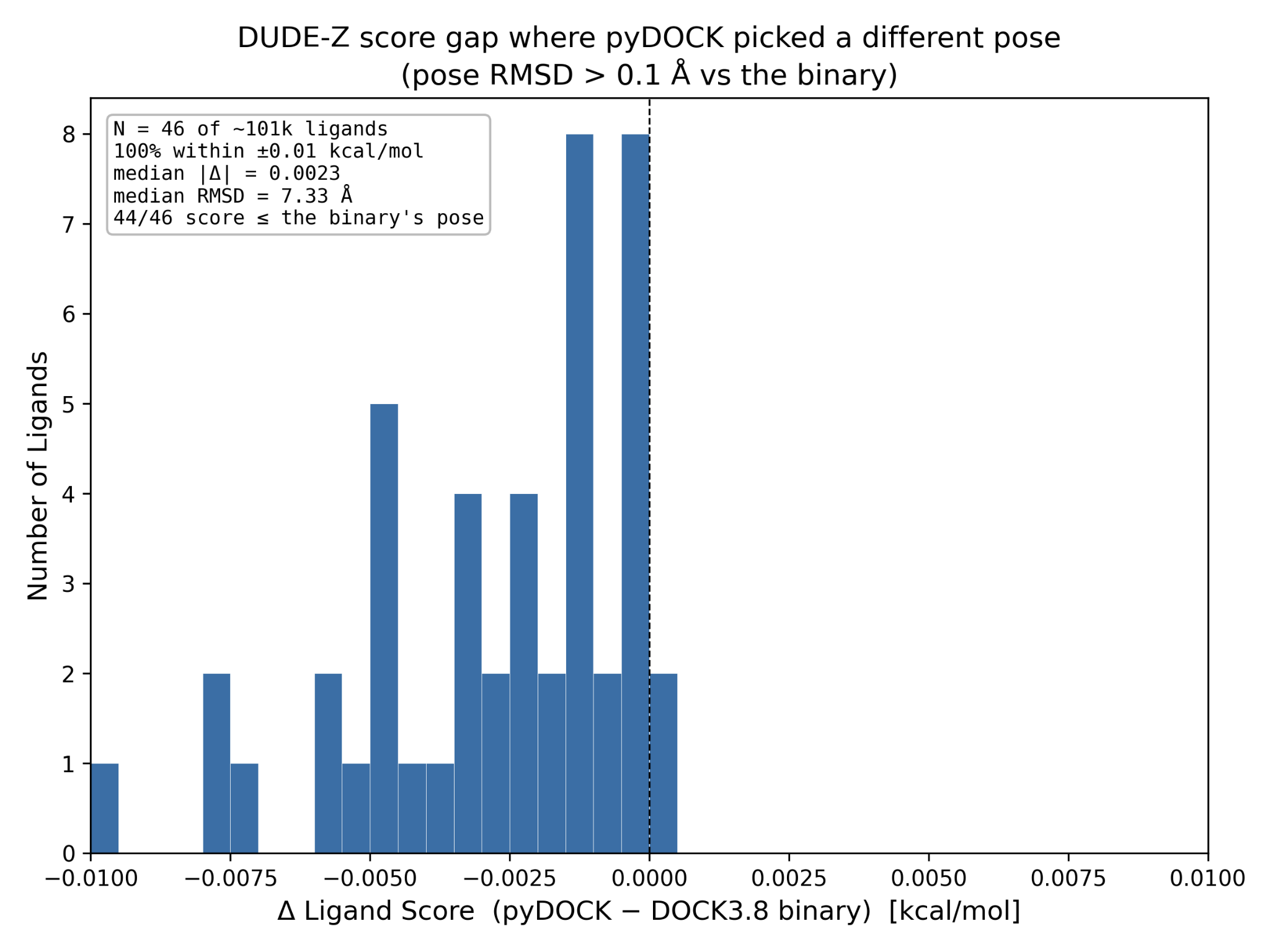

**Figure S2.** Distribution of score difference between pooled DUDE-Z poses that differed between pyDOCK and DOCK3.8 binary. Median score difference is 0.0023 kcal/mol, while all poses were within 0.01kcal/mol in score, indicating pyDOCK picked pose is within reimplementation scoring noise of DOCK3.8 binary pose score.

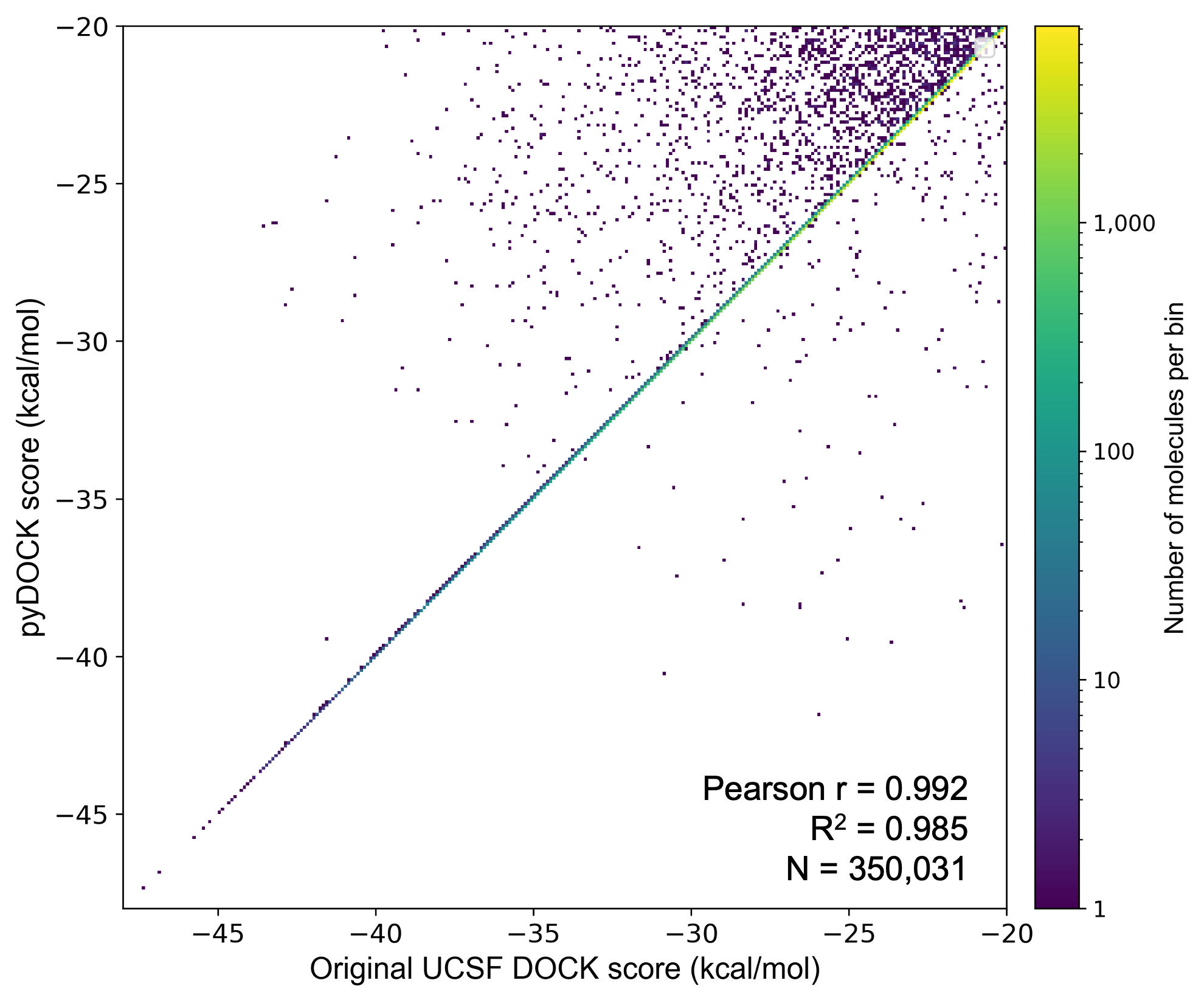

**Figure S3.** Score correlation of pyDOCK and original DOCK3.8 campaign’s reported score of top 350,031 compounds in 𝛼2A docking screen (under -20 kcal/mol) when the stochastic minimizer is turned off.

**Supplementary Dataset 1.** Computational performance on consumer hardware for DUDE-Z docking: hardware configuration, library size, wall-clock time, peak memory, and cluster-equivalent CPU hours. supp_data_1_dudez_docking_time.xlsx

**Supplementary Dataset 2.** Rank and score comparison between pyDOCK and DOCK3.8 for 𝛼2A large-scale docking campaign. supp_data_2_a2a_retro_lsd.xlsx

**Supplementary Dataset 3.** Rank and score comparison between pyDOCK and DOCK3.8 for TAAR1 large-scale docking campaign. supp_data_3_taar1_retro_lsd.csv

**Supplementary Dataset 4.** Rank and score comparison between pyDOCK and DOCK3.8 for D4 large-scale docking campaign. supp_data_4_d4_retro_lsd.csv.gz
